# Trypsin-dependent priming of virus entry and membrane fusion for a high-pathogenicity enteric coronavirus through S1’, a novel cleavage site in spike domain D

**DOI:** 10.64898/2026.12.28.776478

**Authors:** Annette Choi, Zhenzhen Zhai, Carolina Menchaca, Ximena A. Olarte-Castillo, Gary R. Whittaker

## Abstract

The coronavirus spike protein is structurally complex and subject to a high degree of functional regulation through conformational changes and proteolytic cleavage events. Alphacoronaviruses are distinct from betacoronaviruses such as SARS-CoV-2 in two important ways; they are generally considered to cleaved at only a single location on spike, and they also contain a functional duplicate of domain A (structurally comprising a lectin-like fold) at the N-terminus of the spike protein— which is known as domain 0 (D0). Variants of several alphacoronaviruses exist that contain deletions of D0, and which have modified virulence and tropism properties. Notably, a recombinant canine-feline coronavirus (FCoV-2/Cyprus/2023; also known as FCoV-23) was recently identified that caused an epizootic linked to the widespread presence of a highly pathogenic virus with a D0-deleted spike protein.

Here, we identify the presence of an exposed structural loop within domain D of the S1 subdomain, close to the S1/S2 boundary, that contains a novel and highly conserved proteolytic cleavage site.; consensus sequence RTRG. The S1’ motif is shared across the viral species *Alphacoronavirus suis* (previously known as *Alphacoronavirus-1)*, which consists of a series of enteric viruses of animals (including FCoV-2/Cyprus/2023) and also includes the human respiratory coronavirus CCoV-HuPn-2018. Using FCoV-2/Cyprus/2023 as a model virus, we show that this site is cleaved readily by trypsin, as well as by other serine proteases such as plasmin and factor Xa, and to a limited extent by cathepsin L—but not by furin. Deletion of the RTRG sequence and an RTR-AAA mutation eliminated S1’ cleavage, and individual arginine mutations indicated redundancy, suggesting trypsin-mediated cleavage at either arginine (R) residue. We show that deletion of the cleavage loop or the RTR-AAA mutation has a notable inhibitory effect on membrane fusion and infection by viruses with a D0-deleted spike, but not on viruses with an intact spike. We propose a priming event for enteric-origin alphacoronaviruses, acting alongside the loss of D0 and cathepsin-mediated triggering of the fusion peptide-proximal S2 site to activate membrane fusion.

## Introduction

Coronaviruses (CoVs) are positive-sense, enveloped RNA viruses that pose ongoing threats to both human and animal health (1). Virus entry is mediated by the spike (S) glycoprotein, which binds to host cell receptors, promotes fusion of viral and cellular membranes, and confers the various tropism properties of the virus (2). The S protein is structurally complex and subject to a high degree of functional regulation through conformational changes and proteolytic cleavage events (3). Membrane fusion requires a dramatic structural transition of the spike from its pre-fusion to post-fusion state (4). CoV S is a class I fusion protein. The prototype such protein, influenza HA, is maintained in a metastable, spring-loaded conformation that (following receptor engagement) must be activated in the low pH of the endosome and requires a proteolytic cleavage event mediated by host proteases to prime and trigger the membrane fusion through exposure of the viral fusion peptide (5, 6). CoVs have expanded on this mechanism through more complex receptor-binding events and, in many cases, distinct protease-mediated priming and triggering events. Overall, the distribution of receptors and proteases within host tissues plays a critical role in shaping viral tropism across the *Coronavirida*e.

Our understanding of CoV fusion activation is grounded in early studies with murine hepatitis virus (MHV), a betacoronavirus in the embecovirus sub-genus (7, 8). The prototype MHV (strain JHM) is highly syncytial, but also highly neurotropic and has receptor-independent spread (9). Other embecoviruses include the human ‘common-cold’ viruses HCoV-OC43, HCoV-HKU1, bovine coronavirus (BCoV), and porcine hemagglutinating-encephalitis virus (PHEV); they likely have a reservoir in rodents (10). With the exception of some laboratory-adapted variants of MHV where point mutants have been selected, the common feature of embecoviruses is the presence of a proteolytic priming site close to the S1/S2 boundary (10–12). This site is cleaved by the ubiquitous host cell protease furin, separating the S1 (receptor-binding) and S2 (fusion) domains, typically during virus assembly and egress. More recently, SARS-CoV-2 (a betacoronavirus in the sarbecovirus sub-genus) has been used to more fully develop our understanding of CoV entry and membrane fusion activation (13). SARS-CoV-2 contains a notable furin cleavage site (FCS) at S1/S2 (13), located in the terminal loop of S1 subdomain 2 (SD2), which comprises a beta-sandwich structural fold. SD2 has been studied as a key regulator of protein stability for engineering stable spike derivatives (14), and contains the naturally occurring gateway mutations D614G and H655Y (15) that are now well recognized to work in concert with the FCS and the S2’ cleavage site to control fusion activation and cell entry. Notably, in the original SARS-CoV-2 WA-1 isolate, mutations or deletions affecting the FCS rapidly emerged upon viral propagation in Vero cells, and the FCS has functionally evolved as the pandemic has proceeded (16–18). Other betacoronaviruses that are primed at S1/S2 include MERS-CoV (a merbecovirus), a virus with notable variability in the priming event (19, 20). Gammacoronaviruses (such as infectious bronchitis virus of chickens) are also universally primed (21). In addition to these protease-mediated events, CoV fusion activation is often tightly linked to receptor usage, notably the conformational changes (up/down) of the receptor-binding domain (RBD), generally comprising domain B within S1 (2).

The *Alphacoronavirus* genus comprises a diverse group of globally distributed CoVs that infect humans and a broad range of domestic and farm animals. This group includes the *Alphacoronavirus suis* species, comprised of feline CoV types 1 and 2 (FCoV-1 and FCoV-2), canine CoV types 1 and 2 (CCCoV-1 and CCoV-2), transmissible gastroenteritis virus (TGEV) of swine, and porcine respiratory CoV (PRCV). Alphacoronaviruses are distinct from betacoronaviruses such as SARS-CoV-2 in two important ways; they are generally considered to be “un-primed,” i.e., cleaved at only a single location on the spike (S2’) located in an exposed loop within S2 (Figure 1). They also contain a functional duplicate of domain A (structurally comprising a lectin-like fold) at the N-terminus of the spike protein—which is known as domain 0 (D0, Figure 1A).

**Figure 1.**
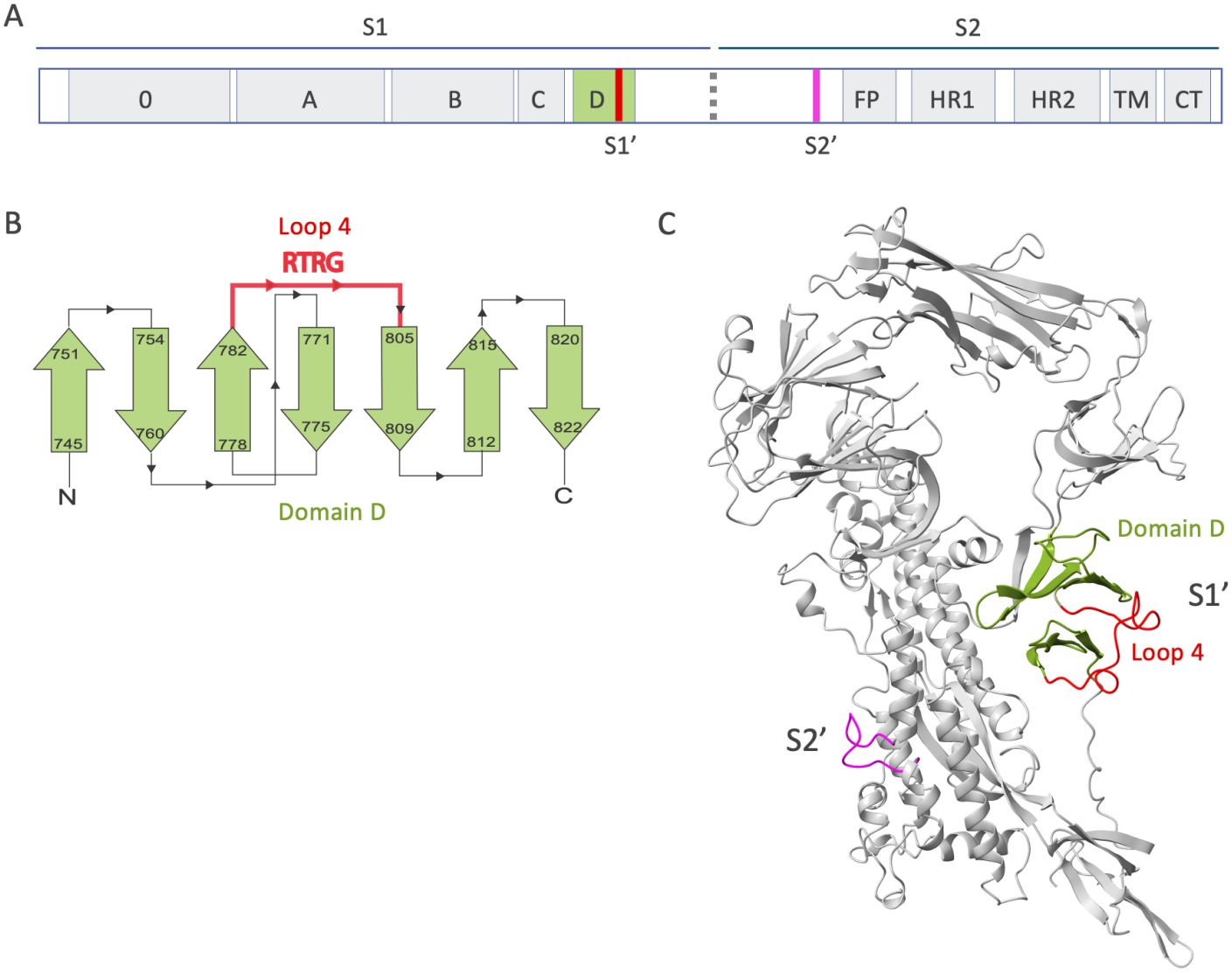
The novel S1′ cleavage site is located in domain D of the spike (S) protein. **A.** Schematic representation of the S protein, showing the S1 and S2 subunits. The region between S1 and S2 (S1/S2) is shown as a vertical dotted line. S1 comprises five domains (0 and A–D), whereas S2 contains five functional regions: the fusion peptide (FP), heptad repeats 1 and 2 (HR1 and HR2), transmembrane domain (TM), and cytoplasmic tail (CT). The S2′ cleavage site is indicated in fuchsia within S2, and the novel S1′ cleavage site is shown in red within domain D (green) of S1, close to S1/S2. **B.** Topological representation of the tertiary structure of domain D, showing its seven antiparallel β-strands (green arrows). Amino acid positions are numbered consecutively from the N- to the C-terminus of the protein. Loop 4 (red) contains the novel S1′ cleavage site, characterized by the RTRG motif. **C.** Tertiary structure of the FCoV-2/Cyprus/23 long spike monomer, with domain D shown in green, loop 4 containing the RTRG motif of the novel putative S1′ cleavage site in red, and the loop containing the S2′ cleavage site in fuchsia.

A recombinant canine-feline FCoV-2 (FCoV-2/Cyprus/23 (Cyprus-23), also known as FCoV-23, was identified in 2023 as the cause of an epizootic in Cyprus. The outbreak was linked to the widespread presence of a highly pathogenic virus with a D0-deleted spike protein displaying rapid entry kinetics and high fusogenicity (22, 23). The high pathogenicity and fusogenicity of FCoV-2/Cyprus/23 do not seem to be linked to its receptor usage or to cleavage at S2’, with fusion triggering occurring in endosomes through cathepsin-mediated cleavage (23). As is now known for other FCoV-2s (24), the D0 of Cyprus-23 spike may regulate virus transmissibility. Deletion of D0 was first demonstrated in PRCV, a deletion variant of TGEV (25), linked to the acquisition of respiratory tropism and reduced pathogenicity, as well as in porcine epidemic diarrhea virus (PEDV); D0 is also missing in the respiratory-adapted virus HCoV-229E -see (26) and references therein.

FCoV-1 is a notable exception to the precept of lack of alphacoronavirus S priming, as it contains an FCS in structural loop 2 of domain D (27). Pathogenic variants of FCoV-1 are now also known to exist that contain deletions of D0 (in addition to FCS modifications) (28), leading to the hypothesis that for these viruses both domain 0 and domain D regulate spike protein function.

Here, we identify a previously undescribed proteolytic cleavage site in the FCoV-2/Cyprus/23 spike protein, which we designate S1’—located in structural loop 4 of domain D and with a consensus sequence of RTRG. Using biochemical and molecular analyses, we demonstrate its presence and function and show that it is conserved within a broader species of *Alphacoronavirus suis (*previously known as *Alphacoronavirus-1)*, including CCoV-2 HuPn-2018 (29), which can cause spillovers into humans. These results refine our understanding of alphacoronavirus spike protein processing—and of transmission and pathogenic potential for these understudied viruses.

## Results

### A novel proteolytic cleavage site is located in an exposed loop in spike domain D

Two versions of the FCoV-2/Cyprus/23 spike naturally exist: a long version (without the D0 deletion, 1,454 amino acids long) and a short version (with the D0 deletion, ranging from 1,225 to 1,244 amino acids long). Based on sequence (accession number PQ133182) and structural data from the FCoV-2/Cyprus/23 long spike protein (23), we identified an exposed structural loop of 23 amino acids (782-SIYNYTNERTRGTAIDSNDVDCE-804) within domain D of the S1 subdomain (Figure 1). We first focused on domain D because it is located near the S1/S2 boundary and consists of seven antiparallel beta sheets (Figure 1B), a location and structural conformation similar to that of SD2 in SARS-CoV-2. SD2 has been shown to contribute to protein stability and to help control fusion activation and cell entry. This exposed loop (structural loop 4) contains the RTRG motif, in which the two arginine (R) residues are predicted to be cleaved by trypsin, yielding a product of approximately 95 kDa.

To assess proteolytic cleavage-activation of FCoV-2/Cyprus/23, we expressed the spike protein in both long and short forms in MLV pseudoparticles, treated the sample with trypsin as in ref. (23), and performed Western blot analysis. This revealed a prominent cleavage product of approximately 95 kD (Figure 2). Based on the molecular weight, we considered this unlikely to be the expected cleavage at S2’ (with an expected product of approximately 70 kD), indicating a second cleavage (priming) site is present within the spike protein. Therefore, we refer to the RTRG motif as the S1’ cleavage site.

**Figure 2.**
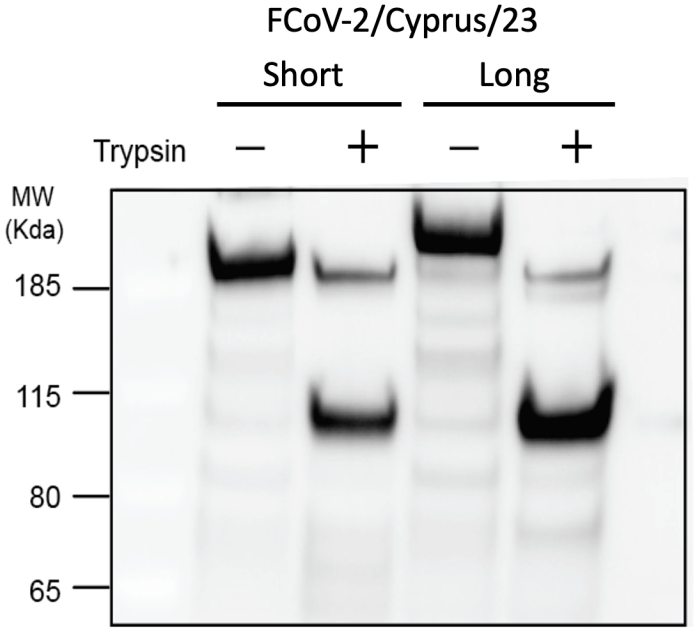
Cleavage of the long and short versions of the spike of FCoV-2/Cyprus/23 reveals a new cleavage site, S1’. Western blot of MLV pseudoparticles expressing the long or short version of the FCoV-2/Cyprus/23 S protein, with or without trypsin treatment. Trypsin-treated samples show a cleavage product of approximately 95 kD.

### The S1’ RTRG motif is shared across the *Alphacoronavirus suis* species

To assess the broad applicability of the RTRG, we performed a multiple sequence alignment of selected members of the *Alphacoronavirus suis* species, including the human coronavirus CCoV-HuPn-2018. We also assessed other alphacoronaviruses, along with selected CoVs outside of the conventional alpha/beta/gamma/deltacoronavirus genera (i.e. luchacoviruses and rhinacoviruses). The RTRG motif was found only in *Alphacoronavirus sui*s, including CCoV-2, TGEV, but not in FCoV-1 (Figure 3). FCoV-1 instead contains a baseline RRSRRS furin cleavage motif located in S1/S2 (27). The RTRG motif was preceded by a variable residue, typically the acidic residues Asp (E) or Glu (D), but also hydrophobic residues such as Ala (A), as in the pantropic CCoV CB/05 (see Figure 3) or Val (V) (not shown). The biological relevance of this variable upstream residue is currently not known.

**Figure 3.**
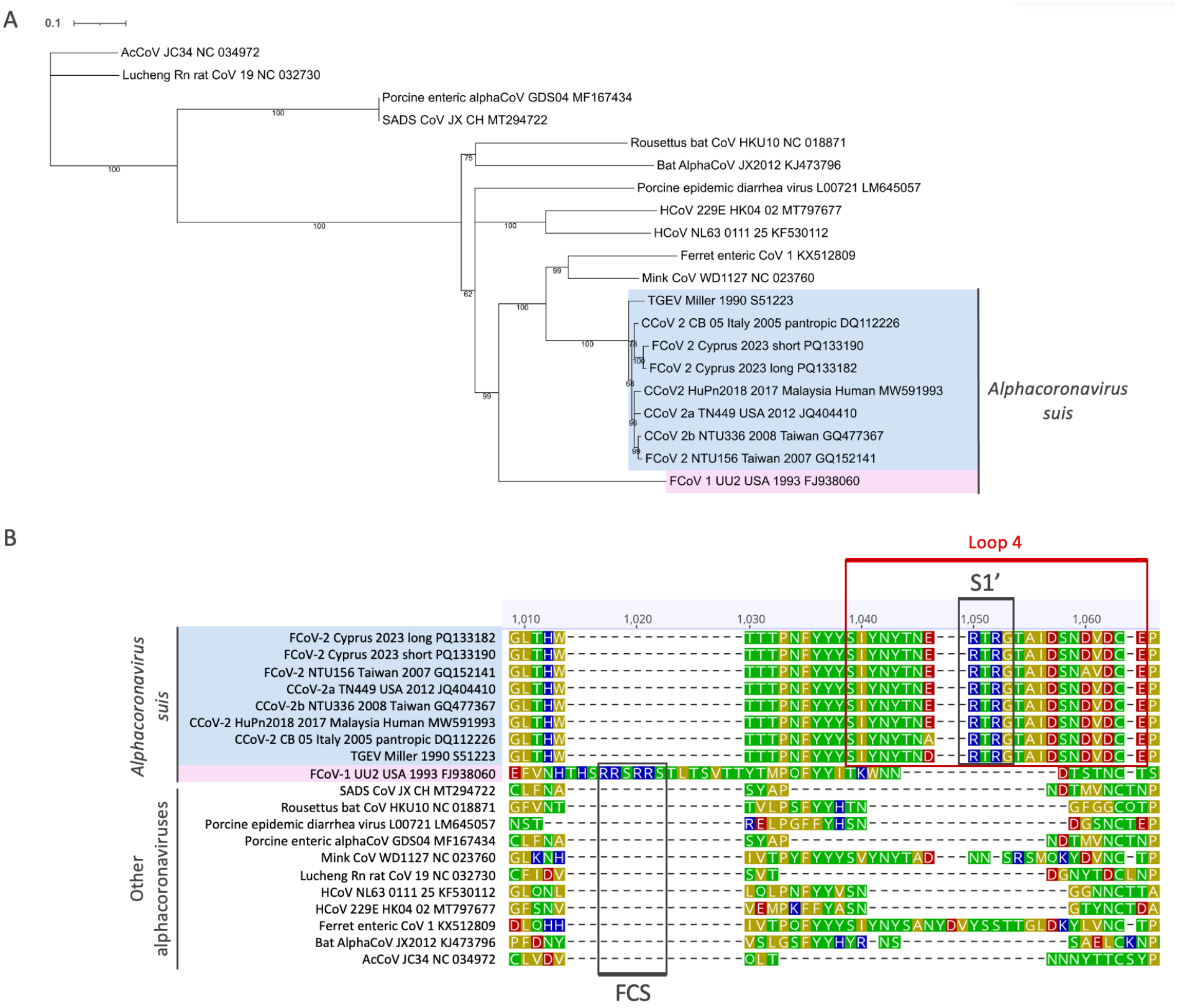
The S1’ RTRG motif is present only in members of the enteric-origin *Alphacoronavirus suis* species. **A.** Phylogenetic tree of the amino acid sequence of domain D of the spike protein of selected Alphacoronaviruses. The *Alphacoronavirus suis* species include FCoV-2, CCoV-2, and TGEV (in blue), as well as FCoV-1 (in pink). **B.** Alignment of the amino acid sequence of domain D, showing loop 4 (in red) containing the putative S1’ cleavage site. The RTRG motif is present only in members of *Alphacoronavirus suis,* including the long and short versions of FCoV-2/Cyprus/23, other FCoV-2, CCoV-2, including CCoV-2 HuPn2018 reported in humans, and TGEV. The motif is not present in FCoV-1, which instead has a furin cleavage site (FCS) upstream of S1’ or other alphacoronaviruses.

### The S1’ RTRG motif is cleaved readily by serine proteases

Using western blot analysis and FCoV-2/Cyprus/23 as a model virus (long spike), we show that S1’ is cleaved readily by trypsin, as well as by other serine proteases such as plasmin and factor Xa, and only to a limited extent by cathepsin L—but not by furin (Figure 4). Short spike was equivalent (not shown). In comparison, S2’ is more readily cleaved by cathepsin L (23).

**Figure 4.**
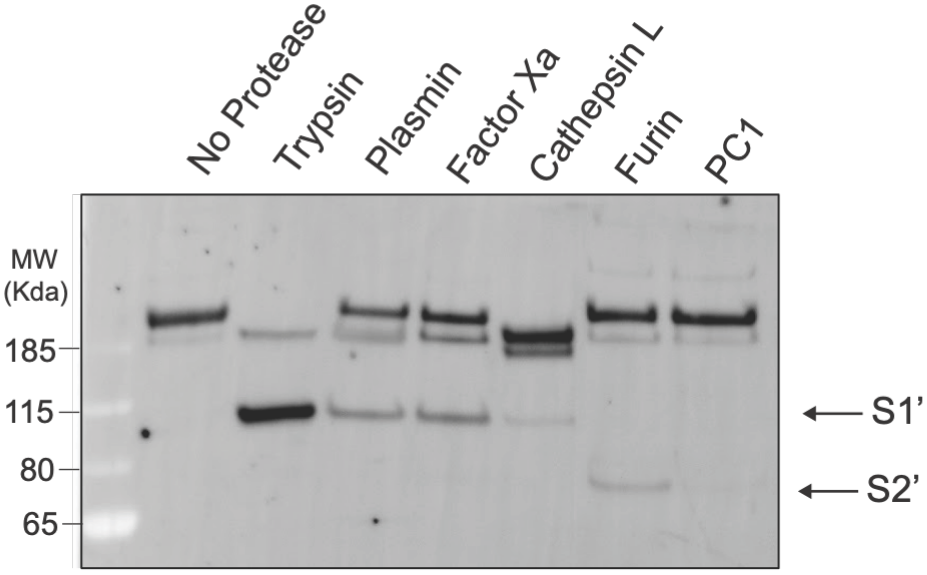
The S1’ cleavage site of FCoV-2/Cyprus/23 is cleaved by serine proteases. Western blot of MLV pseudoparticles expressing the long version of the FCoV-2/Cyprus/23 spike protein treated with exogenous proteases. Samples treated with trypsin, plasmin, factor Xa, and cathepsin L show a cleavage product corresponding to S1’. Cleavage with furin results in a minor product of approximately 80 kDa, which may represent a low level of cleavage at S2’; this is consistent with S2’ being a theoretical furin cleavage site for this virus; see ref.(30). The furin-family member proprotein convertase PC1 did not cleave FCoV-2/Cyprus/23 spike.

### Mutations and the deletion of S1′ RTRG motif abolishes trypsin-mediated cleavage

To examine the functional effects of the structural loop comprising the S1’ motif, we generated two mutants in the long version of S: a mutant in which the RTR motif was exchanged for the AAA motif (RTR-AAA) and a mutant in which the RTRG motif was deleted (Del-S1’). We show that both the RTR-AAA mutation and the deletion of S1’ (Del-S1’) abolished cleavage (Figure 5).

**Figure 5.**
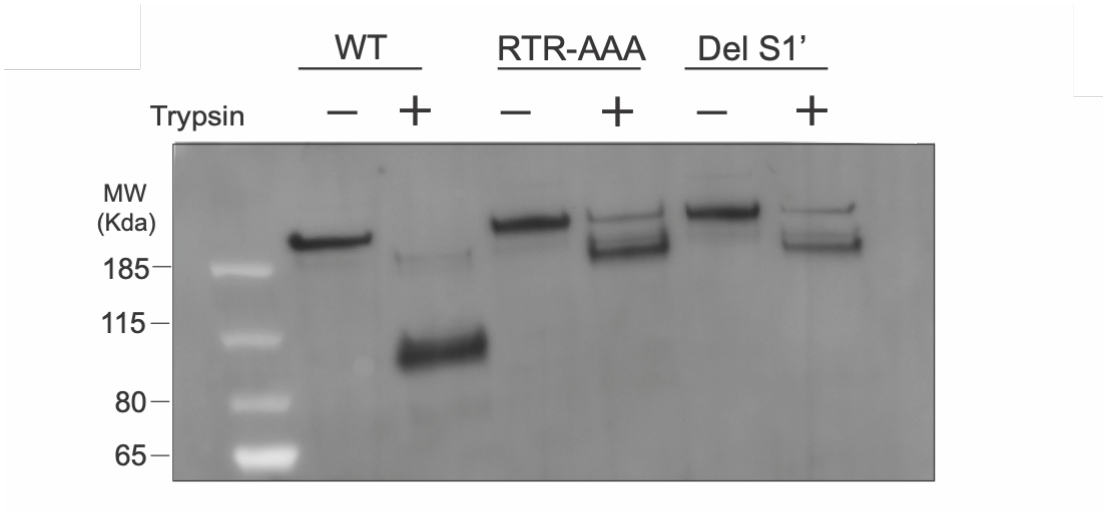
Mutations and deletion of the S1’ RTRG motif abrogate cleavage. Western blot of MLV pseudoparticles expressing the long version of the FCoV-2/Cyprus/23 S protein wild-type (WT), a mutant in which the RTR motif was exchanged for the AAA motif (RTR-AAA), and a mutant in which the RTRG motif was deleted (Del-S1’), with or without trypsin treatment. Only the WT sample treated with trypsin shows a cleavage product corresponding to S1’.

In order to map the specific cleavage position(s) at S1’, we first assessed an N-terminal sequencing approach to identifying novel cleavage sites (31). Purified spike protein from FCoV-2/Cyprus/23 (long) was kindly provided by Drs David Veesler and Alexandra Tortorici (University of Washington) (23). Purified spike protein was treated with trypsin and subjected to N-terminal sequencing though a commercial vendor. Unfortunately, no sequence data consistent with cleavage within the spike protein was obtained, possibly due to chemical blockage of the presumed trypsin-cleaved N-terminus within S1 domain D.

### Cleavage of the S1’ RTRG motif occurs at either R residue

In the RTRG motif, the two R residues are predicted to be cleaved by trypsin. Point mutations of the R residues in the S1’ RTRG motif were generated. Three mutants were generated in the long version of S, including individual mutations **<u>A</u>**TRG and RT**<u>A</u>**G, as well as a double mutant (**<u>A</u>**T**<u>A</u>**G). Trypsin cleavage was observed for the wild-type and both single mutants, but not for the double mutant (Figure 6), suggesting redundancy, presumably because of trypsin-mediated cleavage at either R residue.

**Figure 6.**
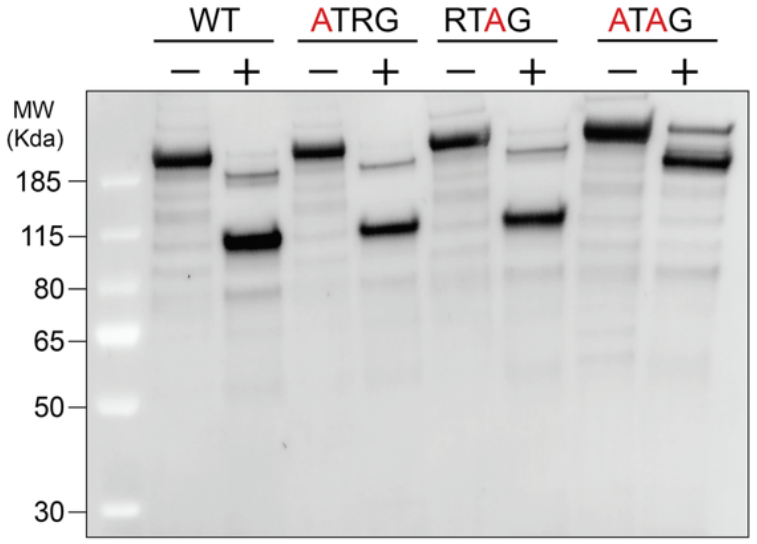
Cleavage of S1’ RTRG motif can occur at either R residue. Western blot of MLV pseudoparticles expressing the long version of the FCoV-2/Cyprus/23 S protein wild-type (WT), two single mutants (**<u>A</u>**TRG and RT**<u>A</u>**G), and a double mutant (**<u>A</u>**T**<u>A</u>**G), with or without trypsin treatment. Cleavage was abrogated only in the double mutant, suggesting that at least one R residue is sufficient for cleavage.

### Synthetic peptides corresponding to S1’ are cleaved by trypsin and cathepsin L, and to a lesser extent by plasmin, but not by furin

To confirm and extend our western blot studies, we used a FRET-paired synthetic peptide corresponding to the S1’ cleavage loop [MCA-TNERTRGTAI-Lys (DNP)]. We treated this peptide with trypsin, plasmin, cathepsin L or furin. We show that sequences corresponding to S1’ are cleaved readily by trypsin as well as by other serine proteases such as plasmin, and also by cathepsin L, but not by furin (Figure 7). Interestingly the RTRG seem to be more readily cleaved by cathepsin L *in vitro* than *in vivo*.

**Figure 7.**
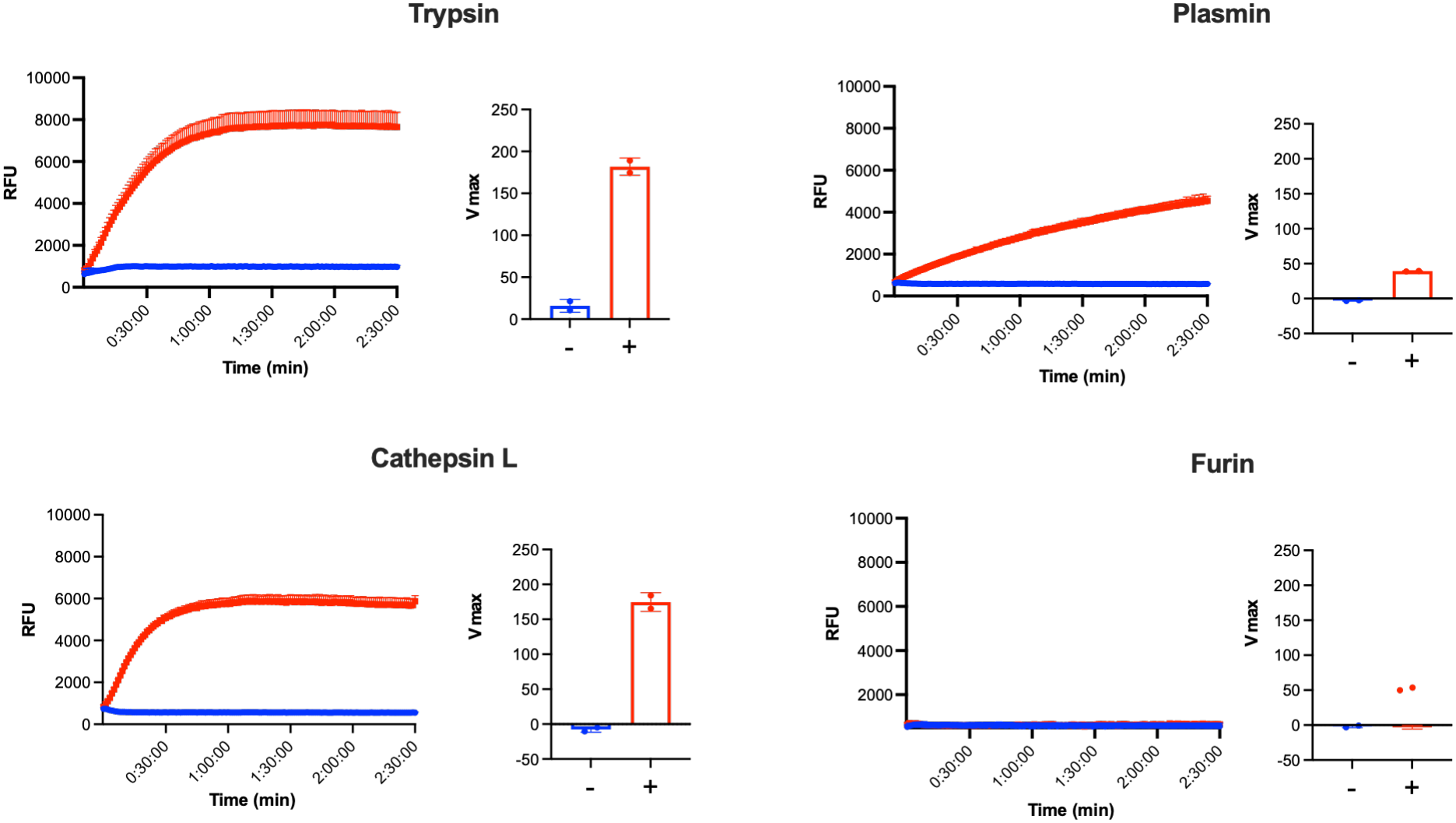
FRET-based cleavage assays of synthetic peptides corresponding to FCoV-23 S1’. The Peptides S1’ used was MCA-TNERTRGTAI-Lys(DNP)). S1’ peptide was cleaved efficiently by trypsin and also cathepsin L, with limited cleavage by plasmin and no cleavage by furin.

### The structural loop containing the S1’ motif regulates spike-mediated membrane fusion activity

To examine functional effects of the structural loop containing S1’, we constructed the RTR-AAA and del S1’ mutants on the background of both the long and short versions of the FCoV-2/Cyprus/2023 spike protein. We expressed these mutants, along with the wild-type S, in FCWF-CU cells and examined cell-cell fusion activity (syncytia formation). As expected, the short spike was highly fusogenic compared to the long spike (not shown); see ref. (23). On the short background, the S1’ loop deletion (Del-S1’) had a pronounced effect on cell-cell fusion (Figure 8). The RTR-AAA mutant showed a reduced level of cell-cell fusion, but this was modest compared to del S1’. On a long background, we did not reliably observe a difference in fusion activity compared to wild type for either mutant (not shown). These results suggest that the structural loop containing S1’ has a regulatory effect on membrane fusion, but only in combination with the loss D0.

**Figure 7.**
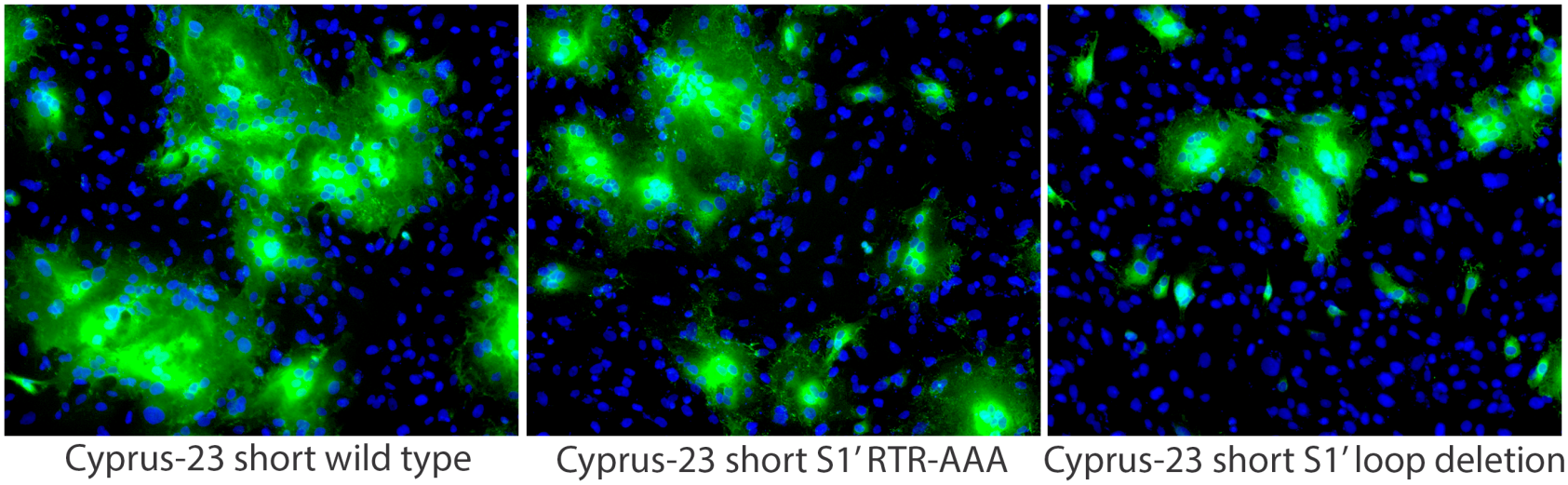
Cell-cell fusion activity of FCoV-2/Cyprus-23 in feline cells. FCWF-CU cells were transfected with the FCoV-2/Cyprus-23 short spike (wild type and mutants) and cells were fixed and cell-cell fusion was recorded by immunofluorescence microscopy at 6 h post-transfection, using an anti-HA-tag antibody (green). Cell nuclei were counterstained with DAPI (blue). Magnification = x200.

**Figure 8.**
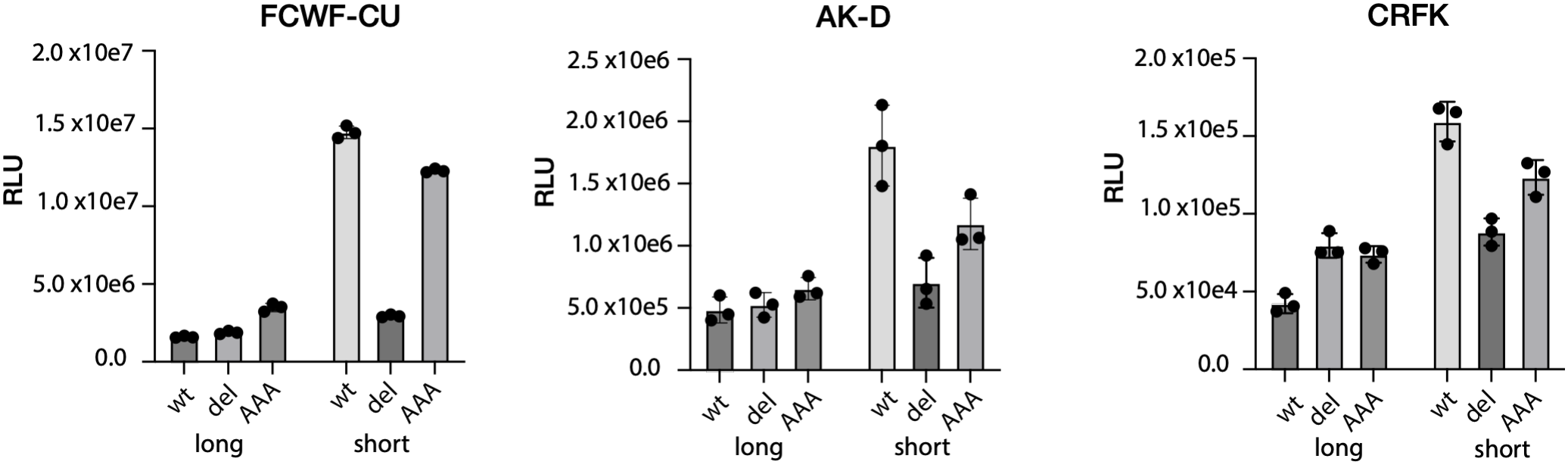
MLV-pseudoparticle infection of feline cells. MLV particles pseudotyped with the FCoV-2/Cyprus-23 long or short spike (wild type and mutants) were used to transduce FCWF-CU, AK-D or CRFK cells. Luciferase reporter gene expression (RLU) was recorded at 16 h post-transduction).

### The structural loop containing S1’ motif regulates FCoV-2/Cyprus/2023 spike-pseudotyped virus infection

To date, FCoV-2/Cyprus/2023 has not been isolated in cell culture, in either the long or short spike form. To further examine functional effects of the structural loop containing S1’, we constructed the RTR-AAA and Del-S1’ mutants on the background of both the long and short versions of the FCoV-2/Cyprus/2023 spike protein in virus-like particles (pseudoviruses). As expected, pseudoparticles containing the short spike were highly infectious compared to the long spike (23). We expressed these mutants, along with the wild type S and generated modified spike-pseudotyped murine leukemia virus particles (MLV-pseudoparticles), as in ref (32). We first used these pseudoparticles to infect FCWF-CU cells, our reference feline cell line that is highly infectious for FCoVs (33). On a long background, we did not reliably observe a difference in virus infection compared to wild type for either mutant (Figure 9). In contrast, on the short background, the S1’ loop deletion (Del-S1’) had a pronounced effect on virus infection (Figure 8), bringing the level of virus entry approximately in line with the long versions of spike. The RTR-AAA mutant showed a reduced level of virus infection, but this was modest compared to the deletion of S1’.

**Figure 9.**
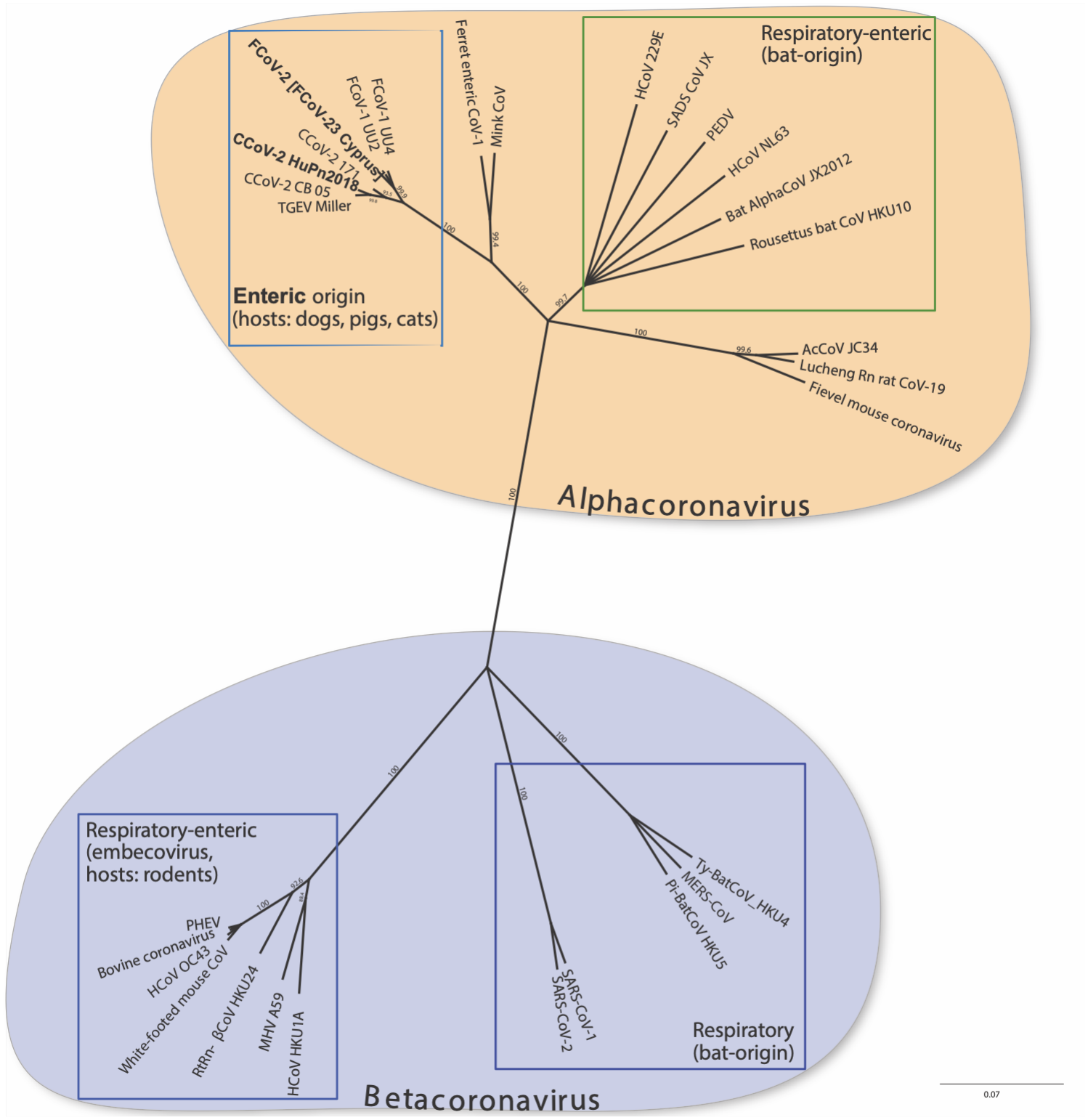
Phylogenetic summary of the RdRP sequences of enteric-origin coronaviruses found in dogs, pigs and cats; *Alphacoronavirus suis/Alphacoronavirus-1*, compared to other representative bat- and rodent-origin alphacoronaviruses (green box) and betacoronaviruses (purple box). Also shown are mustelid-origin alphacoronaviruses (*Alphacoronavirus-2*) and divergent viruses (luchacoviruses) from rodents and Eulipotyphla, e.g. shrews.

To show the general applicability of these results, we replicated this experiment in two other feline cell lines (AK-D and CRFK), and while overall transduction was less efficient in these cells, the general trend of FCWF-CU was reproduced (Figure 9). These results suggest that the structural loop containing S1’ also has a regulatory effect on virus entry and infection, but only in combination with the loss of D0, implying cross-talk between the NTD and domain D.

## Discussion

For enveloped viruses, pathogenesis and tropism are strongly linked to the function of the viral envelope (or fusion) protein. Membrane fusion is a fundamental event for the infection of a cell by an enveloped virus, and such viruses have evolved often sophisticated regulatory mechanisms to prevent premature activation of fusion. The most well studied viral fusion event is that of influenza hemagglutinin (HA) (6), which is proteolytically primed for membrane fusion through a single cleavage site, or sequence motif, immediately upstream of the viral fusion peptide (4, 34). In their natural host (aquatic birds), influenza A viruses are largely gastrointestinal with priming occurring through trypsin in the enteric tract; in humans, the virus is largely respiratory with priming occurring through a set of more specialized (and tightly regulated) trypsin-like serine proteases (TTSPs) expressed in the cells of the respiratory tract (35, 36). Fusion triggering for HA is mediated through the low pH present in endosomal compartments of the cell. The exception to this foundational activation process for HA is with highly pathogenic avian influenza, where genetic insertion of a multi-basic cleavage site allows priming occurs through furin or furin-like proteases found in the Golgi compartment of all cells, and where the fusion pH trigger is adjusted to compensate for the altered site of proteolytic priming, and which allows for systemic spread.

Coronaviruses have a more complex fusion activation process. The most studied coronavirus is now SARS-CoV-2, a betacoronavirus, where the fusion protein (spike, or S) is additionally regulated through interaction with its receptor (ACE2 in the case of SARS-CoV-2), via the receptor-binding motif (RBM) found in domain B. With regards to proteolytic activation, SARS-CoV-1 (along with the avian coronavirus IBV) was originally shown to have two cleavage sites (S1/S2 within domain D) and S2’ close to the fusion peptide within S2 (37, 38)—effectively separating the priming and triggering events. For SARS-CoV-2, priming occurs through Golgi-localized furin at a genetically inserted furin cleavage site (FCS), and triggering occurs through a conserved S2’ motif via, typically via a TTSP present on the cell surface; however, additional proteases such as endosomal cathepsins or cell surface MMPs may also play a role depending on the cell type in question. It is now well known that viral pathogenesis for SARS-CoV-2 is affected by modifications to the furin cleavage site, including deletions that shift proteolytic priming and fusion activation to endosomal compartments where cathepsins are typically located. However, many of the first principles of how this may affect systemic spread of SARS-CoV-2 at the cell or tissue level remain to be developed.

Alphacoronaviruses differ significantly from betacoronaviruses in having an additional structural domain (domain 0) at the N-terminus of spike (26). This can have profound regulatory effects on fusion activation (23) and may be genetically deleted upon adaptation to the respiratory tract (26), especially as these viruses emerge from their bat reservoirs. Alphacoronaviruses in the species *Alphacoronavirus-1* (*Alphacoronavirus suis*) appear to be ancestrally enteric, with no evidence of a bat-origin. Because of this enteric base, and the presence of high levels of digestive enzymes in the enteric tract, first principles suggest that these viruses may need additional measures to protect their fusion regulation machinery, and because of this may need to be protected from premature fusion activation through a ‘third layer’ of regulation, possibly accounting for the presence of the additional domain 0—which can be present in either a proximal or swung-out conformation as way to regulation this protective layer. However, the presence of domain 0 likely adds an extra layer of complexity to protein folding and assembly, suggesting a model whereby domain 0 is often ‘removed’ genetically when the virus moves out of the enteric tract (24, 25), as it is no longer needed for protection from enteric (and unregulated) trypsin and equivalent enzymes. The involvement of the receptor (APN in the case of most family members) with regard to fusion activation is not well understood.

To date, with the exception of feline coronavirus type 1 (FCoV-1), alphacoronaviruses have been considered to have ‘un-primed” spike proteins. FCoV-1 is highly distinct in having a furin cleavage site (FCS) in domain D, and in evolving within-host to be highly pathogenic and macrophage-tropic, a process heavily linked to modifications of its FCS (39, 40). FCoV-2s (such as FCoV-23) are distinct canine-feline recombinant viruses that do not have an FCS and to date have been considered to be unprimed.

The presence of the S1/S2 cleavage site varies substantially among coronavirus genera (alpha, beta, gamma, and delta). Certain circulating betacoronaviruses, including SARS-CoV, SARS-CoV-2, and MERS-CoV, as well as gammacoronaviruses and betacoronaviruses within the Embecovirus sub-genus, typically undergo S1/S2 cleavage. In contrast, circulating alphacoronaviruses were long thought to lack S1/S2 sites, with the exception of feline coronavirus type I (FCoV-1). S1/S2 cleavage is often lost through point mutation or deletion when viruses adapt to cell culture or undergo within-host adaptation and selection.

Here, we characterize a spike novel cleavage-activation site present within spike domain D of a group of enteric-origin alphacoronavirus that comprise the species *Alphacoronavirus suis* (formerly known as *Alphacoronavirus-1*); see Figures 1 and 2. Viruses in this species are widespread in cats, dog and pigs, as well as present in certain wildlife carnivore species such raccoon dogs and ferret badgers. A related species also occurs in mustelids, such as ferrets and mink. In some cases (notably in cats and ferrets) these viruses can mutate within-host to become highly pathogenic; in the case of feline coronaviruses this has been linked to mutations, and indels in spike structural domains 0 and D (26). These alphacoronaviruses are distinct from bat-origin alphacoronavirus (including porcine epidemic diarrhea virus (PEDV), and HCoV-229E and HCoV-NL63 which are respiratory in humans), and highly distinct from the more widely studied bat- and rodent-origin betacoronaviruses (see Figure 9).

Overall, we identify a previously undescribed proteolytic cleavage site in the enteric-origin FCoV-2/Cyprus/23 spike protein, which we designate S1’—located in structural loop 4 of domain D, and having a consensus sequence RTRG. Using biochemical and molecular analyses, we demonstrate its presence and function and show that it is conserved within a broader species of *Alphacoronavirus suis (Alphacoronavirus-1)*, including the canine coronavirus HuPn-2018 (29), which can cause spillovers into humans. These results refine our understanding of alphacoronavirus spike protein processing— and of transmission and pathogenic potential for these understudied viruses. In this context, it is currently unclear if membrane-bound trypsin-like serine proteases (TTSPs) that may be present in respiratory or enteric tracts, such as TMPRSS2, can substitute for trypsin itself.

In addition to an understanding of receptor interaction, the mapping spike protease cleavage sites and the host proteases that activate them is essential for understanding coronavirus biology and predicting spillover events that threaten public health. Alphacoronaviruses (as typified by HCoV-229E, but with the exception of FCoV-1) are currently thought to only use contain an S2’ cleavage site for fusion activation (41), with triggering via a TTSP or a cathepsin (but generally not by furin); however, our data suggest that priming may be a more universal feature. While the repertoire of host receptors used by coronavirus spike proteins is relatively limited, utilization of host proteases is far more diverse.

Our data imply notable cross talk between the spike NTD and domain D (as also seen for SARS-CoV-; albeit in this case with a furin-cleaved domain D, and with domain A (and not domain 0 as this a lacking in betacoronaviruses (42). We also note the now well documented stabilizing role of domain D in SARS-CoV-2; proteolytic cleavage would be predicted to notably destabilize the spike protein (as seen for the SARS-CoV-2 and its FCS) and promote variant fitness, along with other mutations in domain D (15). Overall, we conclude that the structural loop containing S1’ has a regulatory effect on virus entry and infection, but only in combination with the loss D0—possibly shifting these viruses to more of an endosomal pathway of entry.

### Perspectives

One hypothesis leading from our study is that a short spike protein present in FCoV-2/Cyprus/23 has a mandatory priming event that is necessary for virus entry. Such a process is mechanistically consistent with a gammacoronavirus (e.g. IBV) or an embecovirus (e.g. clinical strains of OC-43)— but driven by trypsin rather than by furin. In contrast, a long spike may have ‘optional’ priming in domain D, as with a sarbecovirus or merbecovirus. In this model, D0 would modulate conformational dynamics, allowing spike relaxation needed for fusion, with the D0 deletions more structurally rigid, and so more priming-dependent.

We present a general model of coronavirus fusion activation (Figure 10). In this model, priming of fusion activation can occur through a combination of proteolytic cleavage events, or deletion in domains 0 and D, and is subject to adaptation through point mutation or indels as coronaviruses evolve. Priming is optional, in a virus-specific manner. Fusion triggering occurs at the S2’ site and is mandatory. Activation may involve other co-factors such as pH and other ions, or small molecules (e.g. sialic acid, free fatty acids).

**Figure 10.**
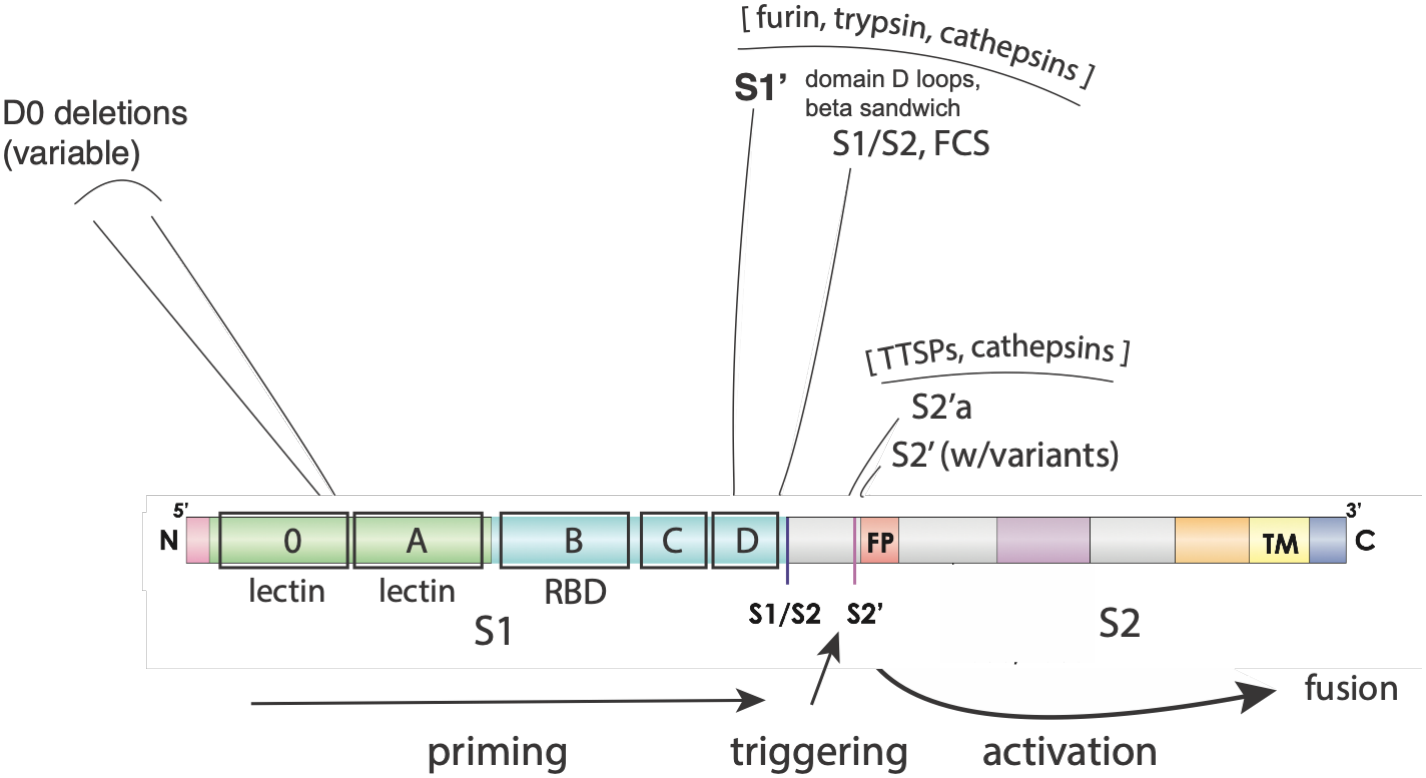
Cartoon model of coronavirus spike protein-mediated fusion activation, showing S1 and S2. Membrane fusion is mediated by the viral fusion peptide (FP), which is triggered by proteolytic cleavage at S2’, including alternate cleavage positions (S2’ variants). S2’a indicates proposed alternative or additional triggering sites for enteric FCoV-1 in the ‘linker region’ within S2, upstream of FP/FPPR (43); protease-specific variation in the specific cleavage residues for S2’ have been proposed, e.g. for SARS-CoV-1 and elastase (44). Priming occurs within specific loops of the domain D beta sandwich. The most well-studied priming event (at S1/S2) is through a furin cleavage site (FCS) in SARS-CoV-2, embecoviruses, gammacoronaviruses and FCoV-1. The alternate priming site (S1’) is mediated via trypsin and is currently only identified in enteric origin *Alphacoronvirus suis* (i.e. CCoV, TGEV and FCoV-2). Domain 0 (D0) may be deleted genetically, see (26) for a review, or as indicated in Fig, 4, proteolytically. Domains 0 and A constitute lectin folds and domain B is the expected receptor binding domain (RBD). TM = transmembrane domain. FP = fusion peptide. The likely protease families responsible for priming and triggered are indicated. Figure is modified from ref (45).

In summary, we propose the following comparative summary of spike protein regulation, contrasting FCoV-2/Cyprus as a representative enteric alphacoronavirus with SARS-CoV-2 as a well-studied respiratory betacoronavirus (Table 1).

**Table 1.**

|  | **SARS-CoV-2 (respiratory)** | **FCoV-2/Cyprus/23 (enteric)** |
|---|---|---|
| **Domain 0** | Absent | Present (variably deleted) |
| **Priming (domain D)** | Furin (S1/S2) | Trypsin (S1’) |
| **Triggering (S2’)** | TTSP, e.g. TMPRSS2 | Cathepsin L |

Our study raises the question of whether loss of D0 is part of a generalizable shift of enteric-origin coronaviruses to a respiratory route of transmission, as documented previously with TGEV and PRCV. While there no evidence for this yet beyond these porcine viruses (e.g. with CCoV-HuPn-2018), this possibility remains a notable concern; we consider that the additional regulatory role for S1’/domain D with the zoonotic-potential *Alphacoronavirus suis* species also needs to be integrated into future pandemic planning.

## Acknowledgements

We thank David Veesler and Alejandra Tortorici for insight and providing purified protein, and all members of the Whittaker Lab for helpful discussion. This work was funded by the Morris Animal Foundation (grant # 26FEANEI-0017) and the Cornell Feline Health Center.

## Methods

### FCoV-2/Cyprus spike protein expression

The FCoV-2/Cyprus/10276/2023 (long) and FCoV-2/Cyprus/2023 (short) proteins, containing a C-terminal HA tag, were expressed as described in Tortorici et al., see ref (23).

### FCoV-2/Cyprus cell-cell fusion (syncytia formation) assays

Cell-cell fusion assays were performed essentially as in Tortorici et al., see ref (23).

### MLV pseudotyped virus production

MLV pseudotyped particles were produced as previously described (32). Briefly, HEK-293T cells were seeded at 5 x 105 cells/ml in 6 well plates (Costar) a day before transfection. At ∼60% confluency, cells were transfected with 800 ng of pCMV-MLV gag-pol, 600 ng of pTG-Luciferase, and 600 ng of pCDNA3.1 FCoV-23 S short, pCDNA 3.1 FCoV-23 S long, pCAGGS empty vector as a negative control, or pCAGGS-VSV-G as a positive control and incubated at 34°C. Supernatants were collected 48 h post-transfection, cell debris was removed by centrifugation at 1000g and the supernatants-containing particles were filtered with a 0.45 μm membrane, aliquoted, and frozen at -80°C.

### Pseudotyped MLV infection

FCWF-CU cells were seeded at 3-5 x 105 cells/mL in a 24-well plate (Costar) and cultured at 37°C. At ∼90-100% confluency, cells were infected with 200 μL of MLV particles and incubated on a rocker at 37°C. After 1.5 hours, 300 μL of the corresponding complete media was added to cells. After 72 h, cells were lysed with 100 μL of 1X luciferase cell culture lysis reagent (25 mM Tris-phosphate pH 7.8, 2 mM DTT, 2 mM 1,2-diaminocyclohexane-N,N,N ’,N ’-tetraacetic acid, 10% glycerol, 1% Triton X-100, Promega), and luminescence was measured using the Luciferase Assay System (Promega). Luciferase activity was measured by adding 20 μL of luciferin substrate to 10 μL of cell lysate, using a GloMax 20/20 luminometer (Promega). MLV infection assays were performed in triplicate.

### Spike protease cleavage assays

2ml of MLV particles were ultracentrifuged 110,000 x g for 1:30 hours. Pellet was washed with ice cold PBS by doing another round of ultracentrifuge at 110,000g for 1 hour. Pellet was resuspended with respective protease buffer and 2ul of protease (Factor Xa, trypsin, Cathepsin L, Plasmin, Furin, and PC1) was added and incubated at 37C for 2 hours. After incubation, samples were immediately prepared for SDS-PAGE and western blotting.

### Fluorogenic peptide cleavage assays

An FCoV-2/Cyprus/23 S1’ fluorogenic peptide [MCA-TNERTRGTAI-Lys (DNP)] corresponding to the S1’ region (domain D loop 4) was synthesized by Biomatik with a 7-methoxycoumarin-4-yl acetyl (MCA) group covalently bound at the N-terminus end and a 2,4-dinitrophenyl (DNP) group at the C-terminal end was used as a substrate in a fluorogenic peptide cleavage assay performed as described previously (46). Briefly, FCoV-23 S2’ peptide was resuspended in water to 1mM and cleavage was performed in a black, flat-bottom 96-well plate (Costar) in a total volume of 100 μL/well as follow: 94.5 μL of enzyme-specific buffer, 5 μL of S2’ fluorogenic peptide was added to each well (50 μM/well), and 0.5 μL of protease. TPCK trypsin (Thermofisher Scientific) was used at 4.3 nM/well in 67 mM NaH2PO4 pH 7.6. Furin (NEB) was used at 1 U/well in 20 mM HEPES-NaOH pH 7.5, 0.2 mM CaCl2, and 1 mM 2-mercaptoethanol. PC1 (NEB) was used at 1 U/well in 100 mM HEPES-NaOH pH 6.0, 1 mM CaCl2, and 1 mM 2-mercaptoethanol. Xa (NEB) was used at 1 U/well in 20 mM Tris-HCl pH 8.0, 100 mM NaCl, and 2 mM CaCl2. Plasmin (Innovative Research) was used at 0.5 μg/mL/well in 100 mM Tris-HCl pH 7.4, 0.1% Tween 20, and 0.1 mM EDTA. Cathepsin L (R&D) was used at 0.5 μg/mL/well in 50 mM MES-NaOH pH 6 , 5 mM DTT, 1 mM EDTA, and 0.005% Brij-35. After buffer, protease, and peptide were mixed, fluorescence was measured every 60 seconds for 2 h at 37°C using the SpectraMax Gemini XPS (Molecular Devices) at an excitation wavelength of 330 nm and an emission wavelength of 390 nm. Data were plotted with relative fluorescent units (RFU) on the y-axis and time on the x-axis. Vmax was calculated by determining the slope of the linear range.

### Western Blot Analyses

18ul of each purified pseudotyped virus or protease treated pseudotyped virus were mixed with 7.5 µL of NuPAGE LDS Sample Buffer 4X (ThermoFisher) and 3 µL of NuPAGE Sample Reducing Agent (DTT) 10X (ThermoFisher), then boiled at 95°C for 10 minutes. The samples were loaded onto a 4–12% NuPAGE Bis-Tris gradient gel (ThermoFisher) and run at 70V in NuPAGE MOPS buffer (ThermoFisher). The PVDF membrane was activated in methanol for 1 minute, and proteins were transferred to the membrane using NuPAGE transfer buffer for 1.5 hours at 200 mA. The membrane was blocked with 5% BSA in TBS-T for 1 hour at room temperature. Anti-HA (Thermofisher) antibody was added to the blocking buffer, and the membrane was incubated at 4°C overnight. After incubation, the membrane was washed three times with TBS-T. Goat anti-mouse IgG H+L secondary antibody was diluted 1:8000 in 5% BSA and incubated at room temperature for 45 minutes with gentle rocking. The membrane was washed three additional times with TBS-T and imaged using a Bio-Rad gel imager.

## Notes

### Competing Interest Statement

The authors have declared no competing interest.

